# From reporter to selector: repurposing *RUBY* for genome editing in maize

**DOI:** 10.64898/2026.12.03.769871

**Authors:** Mateus A. Pessoa, Lucas B. Riboldi, Maísa S. Pinto, Juliana V. A. Nonato, Maria H. F. Bruno, José Hernandes-Lopes, Patricia B. Monteiro, Iris V. O. Hoffie, Jochen Kumlehn, Juliana E. C. T. Yassitepe, Paulo Arruda, Ricardo A. Dante, Sophia V. Gerasimova

## Abstract

Genome editing in maize remains constrained by tissue culture, transformation and regeneration, and recovery of edited events usually relies on antibiotic or herbicide selection that suppresses regeneration. The RUBY betalain reporter has so far served only as a positive marker of transgene integration. Here, we repurpose RUBY as a visual selector of genome editing. A Cas9 construct that simultaneously targets a pre-integrated RUBY transgene and the endogenous VIRESCENT YELLOW-LIKE (VYL) gene allows regenerants showing pigment loss to be identified by eye, without chemical selection, in the maize inbred B104 using morphogenic regulators. A vector with one guide RNA per gene gave 51.7% VYL editing and 100% co-editing fidelity, but with frequent visual escapes. A dual-guide design improved RUBY disruption, yielding a 78.3% visual selection frequency from inoculated embryos, an 89.3% VYL editing rate and 97.4% co-editing fidelity, with only 1.2% visual escapes. RUBY loss also provides a macroscopic proxy for T-mosaicism. In the T-generation, 65.0% of double-negative plants, lacking both Cas9 and RUBY, carried VYL mutations, enabling single-generation recovery of transgene-free edited maize. This framework offers a scalable, chemical selection-free strategy for crop genome editing.

---

Cas endonuclease-based genome editing has revolutionized plant sciences, but remains constrained by *in vitro* culture, transformation, and regeneration. In monocots like maize (*Zea mays* L.), these steps pose significant bottlenecks. While ternary vectors and morphogenic regulators improved *Agrobacterium tumefaciens*-mediated T-DNA delivery and regeneration (Lowe et al., 2016; Zhang et al., 2019), selecting edited events typically relies on antibiotics or herbicides. These agents inflict severe phytotoxic stress, suppressing regeneration and transgene-free plant recovery. Visual reporters offer a compelling alternative, enabling non-destructive identification of transgenic cells. Among these, the *RUBY* system encodes three betalain biosynthesis enzymes, producing a red-purple pigment visible to the naked eye (He et al., 2020). While *RUBY* overexpression provides a rapid visual marker for maize transformation (Lee et al., 2023), it has been used solely as a positive marker of transgene integration.

Here, we exploit *RUBY* pigment loss as a visual proxy for targeted mutagenesis. A Cas9 construct simultaneously edits a pre-integrated *RUBY* transgene and an endogenous locus, establishing a chemical-selection-free platform that prioritizes regenerants with visible RUBY loss. This co-editing strategy visually identifies mutagenesis independent of stable transgene integration, facilitating recovery of transgene-free (Cas9-negative) edited plants as early as the T_0_ generation **(Figure 1a)**. As proof-of-concept, we targeted *VIRESCENT YELLOW-LIKE* (*VYL*), essential for chloroplast maturation (Xing et al., 2014) and an editing reporter (Aesaert et al., 2022; Hernandes-Lopes et al., 2023), in a *RUBY*-overexpressing B104 line **(Figure S1)**.

**Figure 1.**
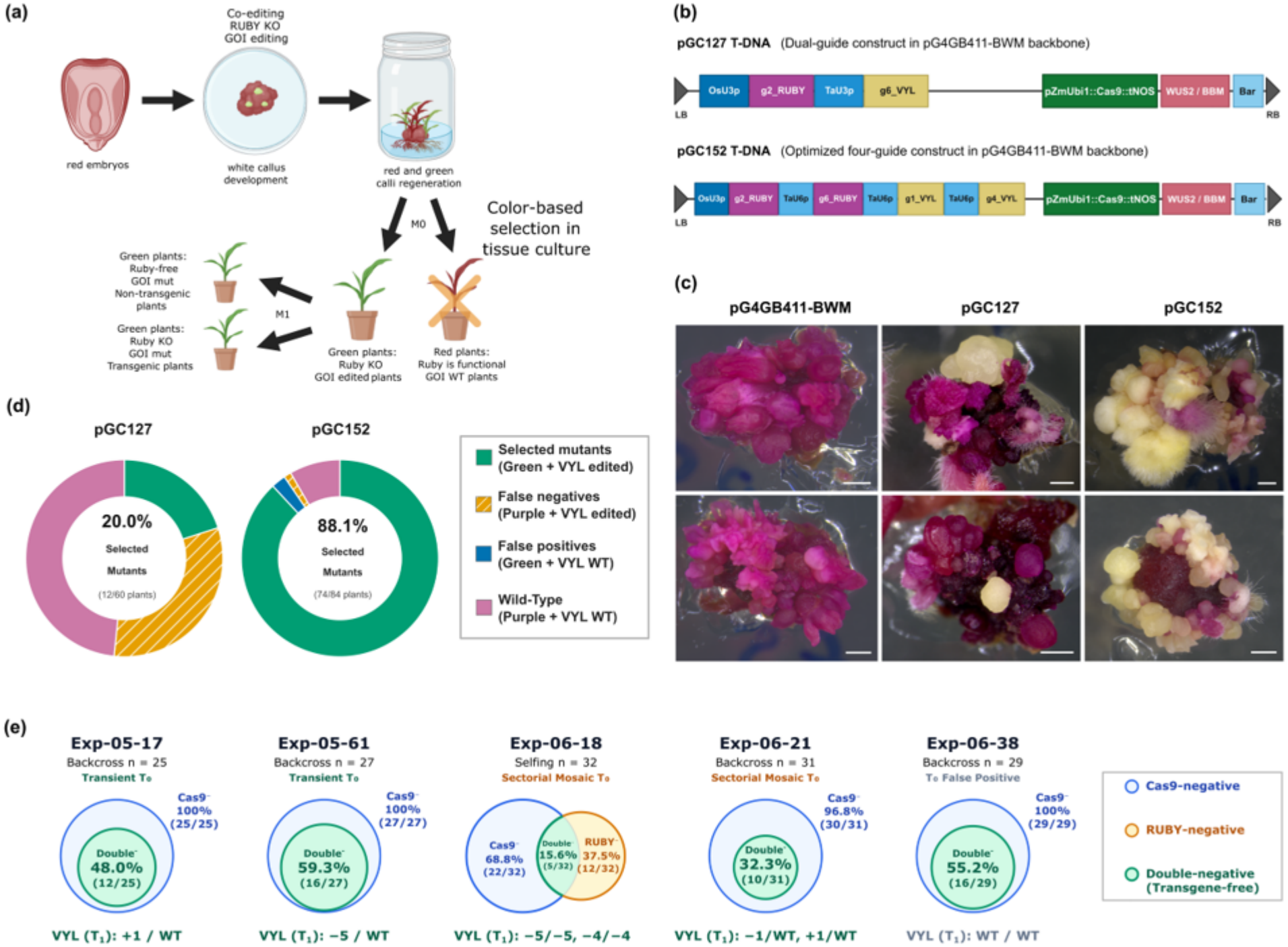
Visual selection framework for selection-free Cas9-mediated co-editing in maize. **(a)** Schematic representation of selection-free visual co-editing strategy using the RUBY reporter. **(b)** T-DNA maps of pGC127 and pGC152, showing Cas9, a morphogenic regulator module *WUS2/BBM* and guide RNA cassettes. **(c)** Somatic embryos transformed with control pG4GB411-BWM, pGC127 or pGC152. Scale bars, 2 mm. **(d)** Co-editing fidelity (pGC127, pGC152): selected mutants, false positives (green, *VYL* wild-type), visual escapes (purple, *VYL* edited), and wild type. **(e)** Euler diagrams of *cas9* (blue) and *RUBY* (amber) segregation in T1; double-negative plants are transgene-free *VYL*-edited mutants.

To establish whether RUBY loss reliably reports targeted editing, dual-targeting vector pGC127 (**Figure 1b**) was designed to simultaneously disrupt *RUBY* (*CYP76AD1*) and *VYL* (**Figure S2; Table S1**). Using *A. tumefaciens*, 343 immature embryos hemizygous for the *RUBY* T-DNA were transformed and cultured without chemical selection, relying on morphogenic regulators (*ZmBbm-P2A-ZmWus2-mCherry*) to promote regeneration **(Methods S1)**. While explants transformed with the empty control vector (pG4GB411-BWM, lacking guide RNAs [gRNAs], Zhang et al., 2019) developed exclusively purple somatic embryos, transformation with pGC127 yielded colorless calli and somatic embryos alongside pigmented ones **(Figure 1c)**. Sixty regenerated plants were phenotypically characterized (eight fully green, six sectorial mosaic, and 46 purple). Notably, pigmentation patterns in these sectorial regenerants demonstrate that the *RUBY* reporter provides a macroscopic proxy for T-mosaicism, otherwise difficult to assess without extensive molecular sampling **(Figure S3)**. Genotyping with target-specific primers **(Table S2)** confirmed mutation rates of 51.7% (31/60) at *VYL* and 20.0% (12/60, comprising five complete knockouts and seven mosaics) at *RUBY* **(Table S3)**. Crucially, co-editing fidelity among these 12 *RUBY*-mutated plants reached 100% (12/12). However, due to suboptimal cleavage using the single *RUBY*-specific gRNA, 19 *VYL*-edited plants retained purple pigmentation, representing visual escapes (false negatives of the visual selection, including one *cas9*-free mutant) **(Figure 1d)**.

To address low RUBY editing and mosaicism, we constructed vector pGC152 with a dual-gRNA configuration per gene: simultaneously targeting two enzymes in RUBY (g2_RUBY for CYP76AD1 and g6_RUBY for DODA) and two sites in VYL (g1_VYL and g4_VYL) using wheat U6-driven gRNA cassettes with an optimized scaffold (Hoffie, 2022; **Figure 1b; Table S1**). Transformations with pGC152 yielded predominantly colorless somatic embryos **(Figure 1c)**. Across three independent experiments, 183 plants were regenerated from 212 inoculated embryos. Editing was visually detected in 166 regenerants, yielding a 78.3% visual selection frequency from starting explants (76% fully green and 2% mosaic). Regenerants developed normally **(Figure S4)** and were acclimatized to the greenhouse. PCR screening of 140 green plants confirmed large VYL segmental deletions in 16.4% (23/140) of individuals **(Figure S5)**. Sanger sequencing and Inference of CRISPR Edits (ICE) analysis of 84 representative plants revealed 90.5% (76/84) visual selection efficiency and an 89.3% (75/84) target editing rate at the VYL locus **(Table S3)**. Biallelic or homozygous knockouts accounted for 81.0% (68/84, RUBY) and 86.9% (73/84, VYL) **(Table S3)**. Co-editing fidelity reached 97.4% (74/76): plants with full or partial RUBY pigmentation loss harbored co-occurring VYL mutations **(Figure 1d; Table S3)**. Conversely, pGC152 exhibited a remarkably low rate of false positives (only two green plants with VYL wild-type alleles; 2.4%) and only a single visual escape (1.2%) among the 84 genotyped individuals **(Figure 1d)**.

Enhanced *RUBY* disruption with pGC152 was driven primarily by the high intrinsic activity of g6_RUBY gRNA targeting *DODA* (87.0% knockout efficiency) rather than g2_RUBY gRNA targeting *CYP76AD1* **(Figure S6)**, demonstrating that disrupting a single enzyme in the polycistronic cassette abolished betalain accumulation. Conversely, both *VYL* gRNAs (g1_VYL and g4_VYL) contributed to mutagenesis **(Figure S6)**, generating an editing profile dominated by +1bp insertions and targeted segmental deletions **(Figure S7)**. This underscores the critical importance of optimizing gRNA expression cassettes in multiplexed designs, combining cleavage predictions with highly active promoters to maximize editing efficiency.

Genome editing requires stable transmission of target mutations while segregating away the Cas9- and gRNA-encoding transgenes. A chemical selection-free regime permits recovery of edited plants derived from either stable T-DNA integration or transient expression. To evaluate germline transmission, T-progeny were generated from five representative T-events (green or sectorial *RUBY* mosaic plants; **Figure S4**). Screening of approximately 30 T-seedlings per line confirmed efficient elimination of the pGC152 T-DNA **(Figure 1e; Table S4)**. Notably, two T-parents were negative for *cas9*, indicating mutations resulted from transient expression rather than stable T-DNA integration. Because the *RUBY* reporter segregated independently, double-negative plants lacking both *Cas9* and *RUBY* transgenes were successfully recovered **(Figure 1e, Table S4)**. Finally, sequencing double-negative T-plants (3–5 per line; n = 23 total) confirmed the stable germline transmission of *VYL* mutations in four of the five evaluated lines (one line represented a T-false positive). Overall, 13 of the 20 genotyped double-negative plants (65.0%) carried *VYL* mutations, demonstrating single-generation recovery of non-transgenic, edited progeny.

In summary, this framework provides a reliable visual proxy for targeted mutagenesis in maize. Notably, recovery rates of edited regenerants substantially exceed those reported for B104 using chemical selection and morphogenic regulators. Traditional protocols exhibit high editing rates but only 6-8% transformation efficiencies (Aesaert et al., 2022; Kang et al., 2022; Vandeputte et al., 2024). By enabling single-generation recovery of transgene-free mutants without phytotoxic constraints, this framework overcomes key bottlenecks, providing a scalable strategy for crop engineering.

## Author Contributions

S.V.G., P.A., and R.A.D. conceptualized and designed the study. M.A.P., L.B.R., and S.V.G. performed the transformation and editing experiments. J.H.-L., M.S.P., M.H.F.B., and J.E.C.T.Y. conducted plant transformation and tissue culture work. J.V.A.N., P.B.M. and J.E.C.T.Y. performed genotyping and plant propagation. I.V.O.H. and J.K. developed the entry vectors for sgRNA expression. M.A.P., J.H.-L., P.A., R.A.D., and S.V.G. analyzed the data. M.A.P., L.B.R., J.H.-L., and S.V.G. wrote the manuscript. All authors reviewed and approved the final manuscript.

## Acknowledgements

This work was funded by grant 2016/23218-0 from Fundação de Amparo à Pesquisa do Estado de São Paulo (FAPESP) and in part by the Brazilian Coordenação de Aperfeiçoamento de Pessoal de Nível Superior (CAPES) -Finance Code 001. Fellowships were granted to M.A.P. (88887.847975/2023-00) by CAPES, to L.B.R. (173550/2023-1) and P.B.M. (167867/2022-9) by Conselho Nacional de Desenvolvimento Científico e Tecnológico (CNPq), to J.H.-L. (381669/2019-0) from EMBRAPA and CNPq, and to M.S.P. (2022/04929-3), J.V.A.N. (2021/01003-0 and 2022/04930-1), M.H.F.B. (2022/04441-0) and S.V.G (2022/09418-7) by FAPESP. pUBQ::RUBY was a gift from Yunde Zhao (Addgene plasmid # 160909; RRID:Addgene_160909). We thank Qi-Jun Chen (China Agricultural University) for the pG4GB411-BWM vector, obtained from MolecularCloud (GenScript; catalog no. MC_0068794) and pCBC-MT1T2 vector obtained from Addgene (Addgene plasmid #50593; RRID: Addgene_50593).

## Data Availability Statement

All data supporting the conclusions of this article are contained within the manuscript and its Supporting Information, with the following exceptions deposited in public repositories. The UBQ::RUBY reporter plasmid (He et al., 2020) is available from Addgene (https://www.addgene.org/160909/). The maize B104 reference genome used for gRNA design is available at NCBI GenBank under accession GCA_910593975.1. gRNA target sequences and primer sequences are listed in Tables S1 and S2. All plant materials, DNA constructs, and protocols described in this study will be made available to non-profit researchers upon reasonable request.

## SUPPORTING INFORMATION

### From reporter to selector: repurposing *RUBY* for genome editing in maize

#### Methods S1. Experimental Procedures

##### Generation of RUBY-expressing donor line

A transgenic B104 maize event carrying the *UBQ::RUBY* construct (He et al., 2020) (Addgene #160909) was generated via *Agrobacterium tumefaciens*–mediated DNA transfer to immature zygotic embryos following Coussens et al. (2012). The primary transgenic individual (T-) was backcrossed to wild-type B104 and subsequently maintained as a hemizygous *RUBY* donor line. For genome editing experiments, hemizygous *RUBY* plants were crossed with wild-type B104, and only visually selected red-pigmented immature embryos were used as starting explants for transformation.

##### Vector Construction (pGC127 and pGC152)

Guide RNAs (gRNAs) were designed with CRISPOR (Concordet and Haeussler, 2018) against the maize inbred B104 reference genome (NCBI assembly GCA_910593975.1), prioritizing high predicted on-target activity and minimal off-target potential. Dual-targeting vector pGC127 (expressing g2_RUBY and g6_VYL) was assembled in the pG4GB411-BWM backbone (Zhang et al., 2019) using Golden Gate cloning on a pCBC-MT1T2 template (Addgene #50593; Xing et al., 2014). Optimized vector pGC152 (expressing four gRNAs: g2_RUBY, g6_RUBY, g1_VYL, g4_VYL with optimized scaffolds and driven by wheat U6 promoters) was constructed by assembling gRNA cassettes into CasCADE modules -(pIK19 backbone) followed by Golden Gate insertion into pG4GB411-BWM.

##### Maize Transformation and Chemical Selection-Free Regeneration

Immature zygotic embryos (1.5–2.0 mm, 12–14 DAP) isolated from *RUBY* B104 donor ears were inoculated with *Agrobacterium tumefaciens* strain EHA105 harboring pGC127, pGC152, or the empty vector pG4GB411-BWM (lacking gRNAs, used as a negative control) following the optimized protocol of Aesaert et al. (2022) modified by Pinto et al. (2025). Embryos were co-cultivated for three days at 21 °C in the dark with the scutellum facing upward on co-cultivation medium. Subsequently, embryos were transferred to non-selective resting medium and incubated for seven days at 25 °C in the dark. Somatic embryo induction, maturation and plantlet regeneration were conducted across sequential maturation, maturation II/rooting and regeneration media without chemical (herbicide or antibiotic) selection, relying entirely on the developmental regulators *WUS* and *BBM* to drive somatic embryogenesis. Rooted T-plantlets were acclimatized in Jiffy-7 pellets under high humidity for 14 days before transfer to soil under controlled growth room conditions (16 h light at 26°C / eight h dark at 22°C).

##### Phenotyping and Genotyping

Infection efficiency was verified three days post-inoculation by mCherry fluorescence using a Leica M165 FC stereomicroscope equipped with an M205FA/M165FC filter. Somatic embryo pigmentation (colorless vs. purple) was evaluated during callus culture. Regenerated T-plants were scored as fully green, sectorial mosaic, or purple. Genomic DNA was extracted from leaf tissues (Wizard® Genomic DNA Purification Kit - Promega, Madison, WI, EUA), and target loci were amplified by PCR using specific primers (Table S2) (GoTaq® DNA Polymerase - Promega, Madison, WI, EUA). Target region-specific amplicons were purified and analyzed by Sanger sequencing followed by Synthego’s Inference of CRISPR Edits (ICE) analysis v3.0 (https://ice.synthego.com/; Conant et al., 2022) to quantify editing efficiencies and allele distributions.

##### Statistical Analysis

Percentage metrics for visual selection frequency and editing rates were derived from three independent biological transformation replicates. Mendelian segregation patterns of the *RUBY* reporter and *cas9* transgene in T-progeny were evaluated using Pearson’s *Chi*-square goodness-of-fit test against theoretical Mendelian expectations (1:1 ratio for backcrosses to B104; 3:1 ratio for self-pollinations). Statistical significance was set at p < 0.05. All statistical tests were conducted using R software v4.3.1 (R Core Team, 2023).

## Supplementary Figures

**Figure S1.**
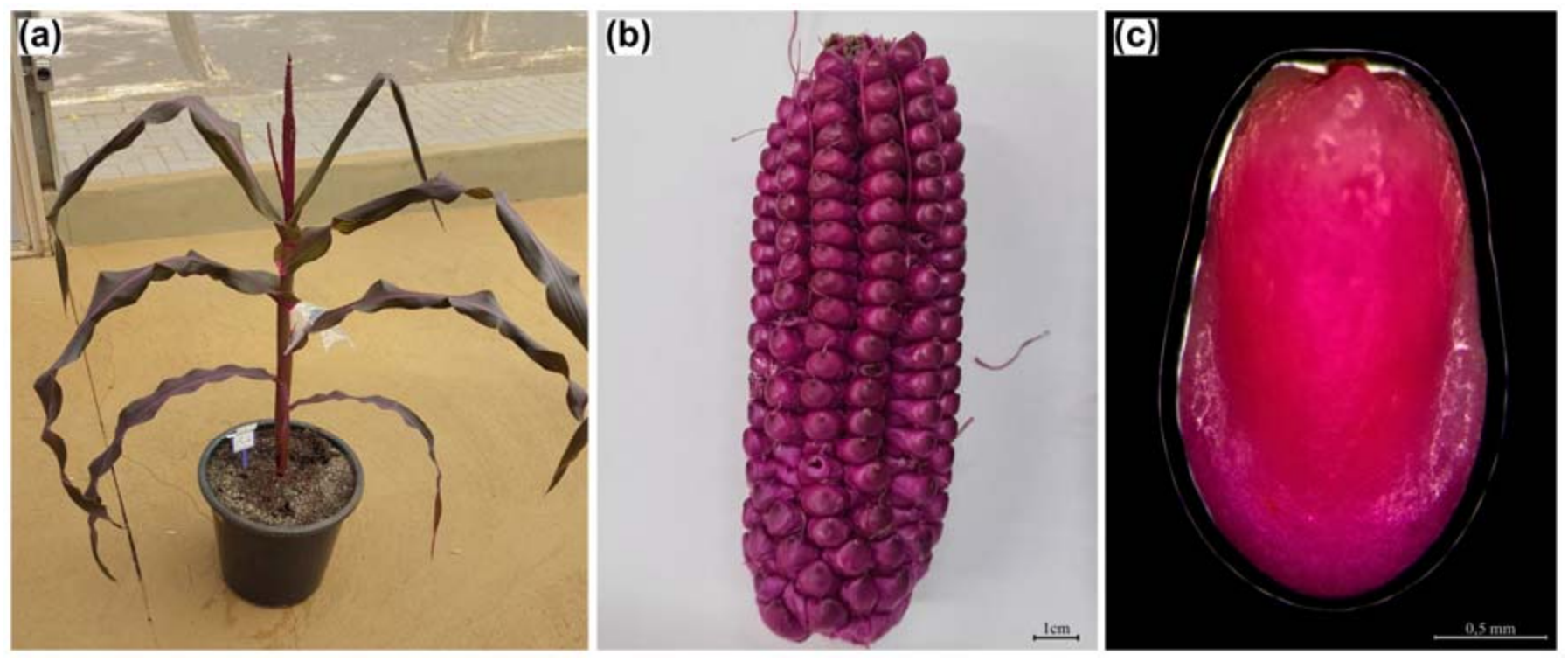
Phenotypic characterization of the RUBY reporter maize donor line. **(a)** Mature transgenic B104 maize plant hemizygous for the UBQ::RUBY cassette, displaying intense red-purple betalain pigmentation throughout vegetative and reproductive organs. **(b)** Mature ear of the RUBY donor line showing characteristic betalain accumulation in kernels. **(c)** Stereomicroscopic image of a red RUBY immature zygotic embryo (12–14 days post-pollination) harvested from a cross between the hemizygous RUBY* donor line and wild-type B104, visually selected as the starting explant for selection-free transformation. Scale bar = 1 cm in (b) and 0.5 mm in (c).

**Figure S2.**
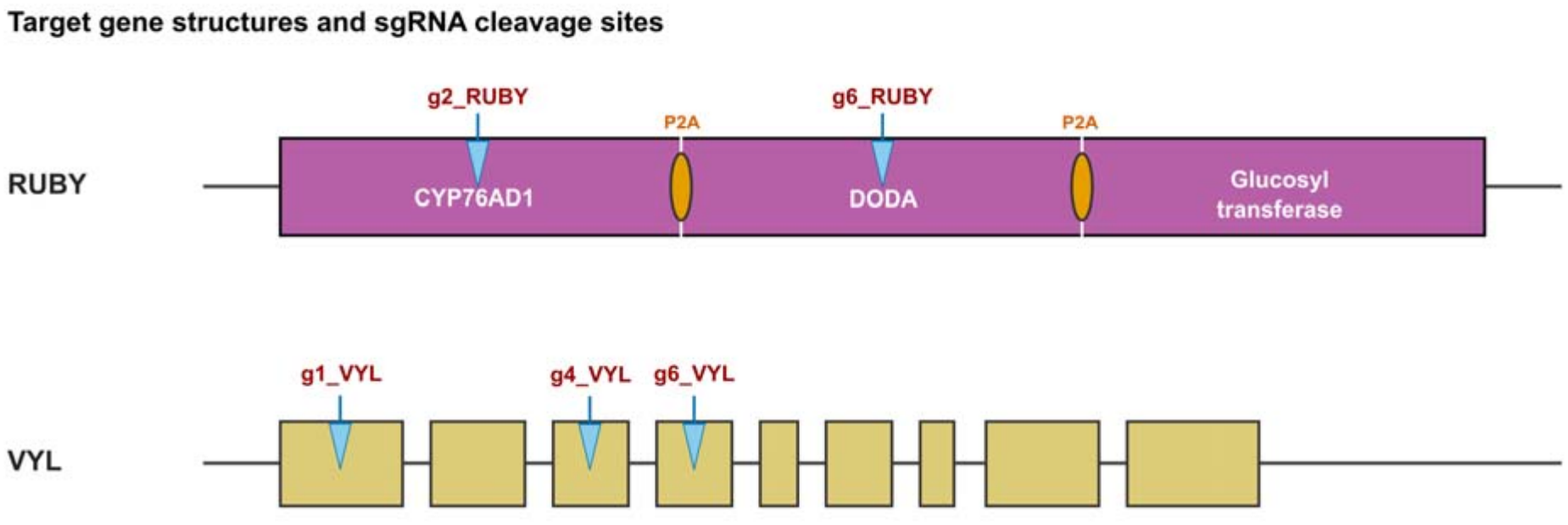
Schematic representation of target gene loci. Structure of the polycistronic *RUBY* reporter cassette (He et al., 2020) and endogenous *Virescent Yellow-Like* (*VYL*) locus in maize (gene Zm00007a00050679 in the B104 inbred line). Blue triangles mark gRNA cleavage sites (g2_RUBY, g6_RUBY, g1_VYL, g4_VYL, g6_VYL). Orange circles indicate P2A ribosomal skipping peptide sequences separating the coding regions of the three betalain biosynthesis enzymes (CYP76AD1, DODA1, and cyclo-DOPA 5-O-glucosyltransferase) in the RUBY construct. Exons are represented by colored boxes and introns by horizontal lines.

**Figure S3.**
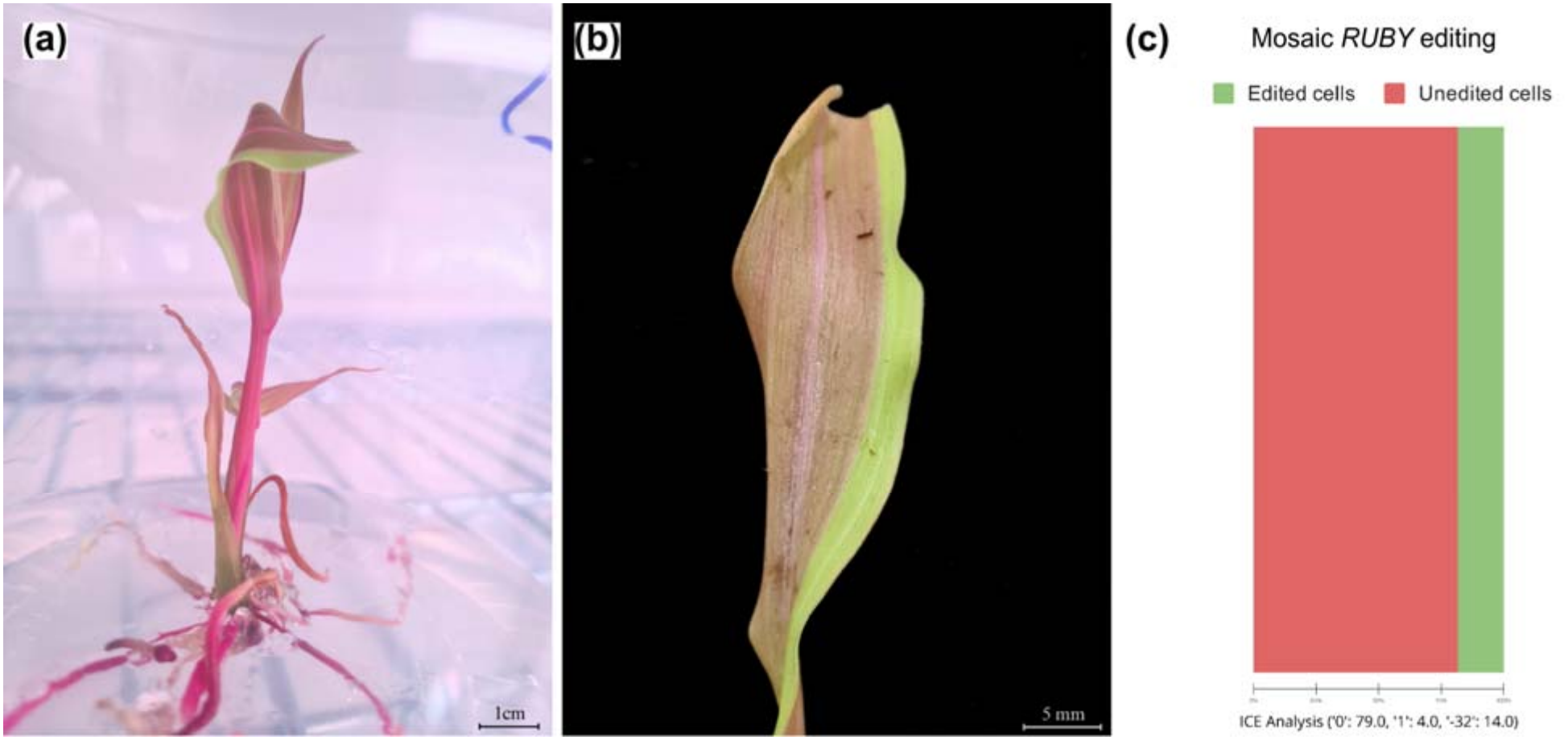
Visual estimation of T-mosaicism using the RUBY reporter. **(a)** Representative image of a sectorial mosaic T-regenerant displaying distinct green (RUBY knockout) and purple (non-edited) tissue sectors. **(b)** Detailed view of the mosaic leaf selected for genotyping, showing clearly delineated edited and wild-type sectors. **(c)** ICE analysis results corresponding to the genotyped mosaic leaf in (b), confirming the presence of multiple alleles and validating the visual phenotype. This visible patterning provides a direct macroscopic proxy for the spatio-temporal activity of the Cas9 and gRNA, enabling straightforward estimation of somatic mosaicism without the need for destructive and extensive molecular sampling.

**Figure S4.**
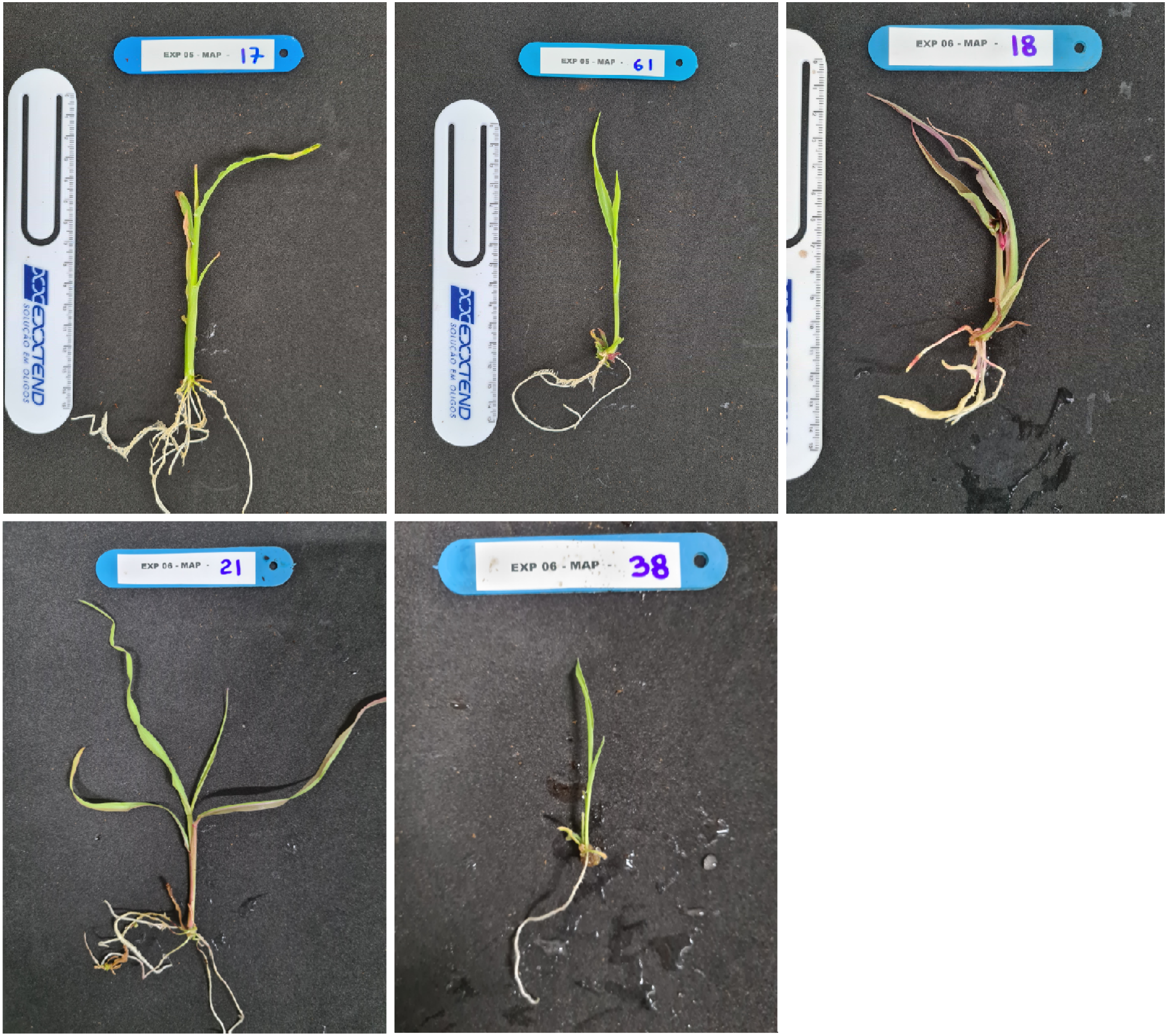
Morphological development and visual phenotypes of representative T_0_ regenerants. Photographs of five representative T_0_ maize plants prior to greenhouse acclimatization, showing healthy vegetative architecture and well-developed root systems enabled by selection-free regeneration. The depicted plants correspond to the five T_0_ parent events evaluated for germline transmission in Figure 1F and Table S4, displaying either fully green phenotypes (Exp-05-17, Exp-05-61, Exp-06-38) or sectorial purple/green chimerism (Exp-06-18, Exp-06-21).

**Figure S5.**
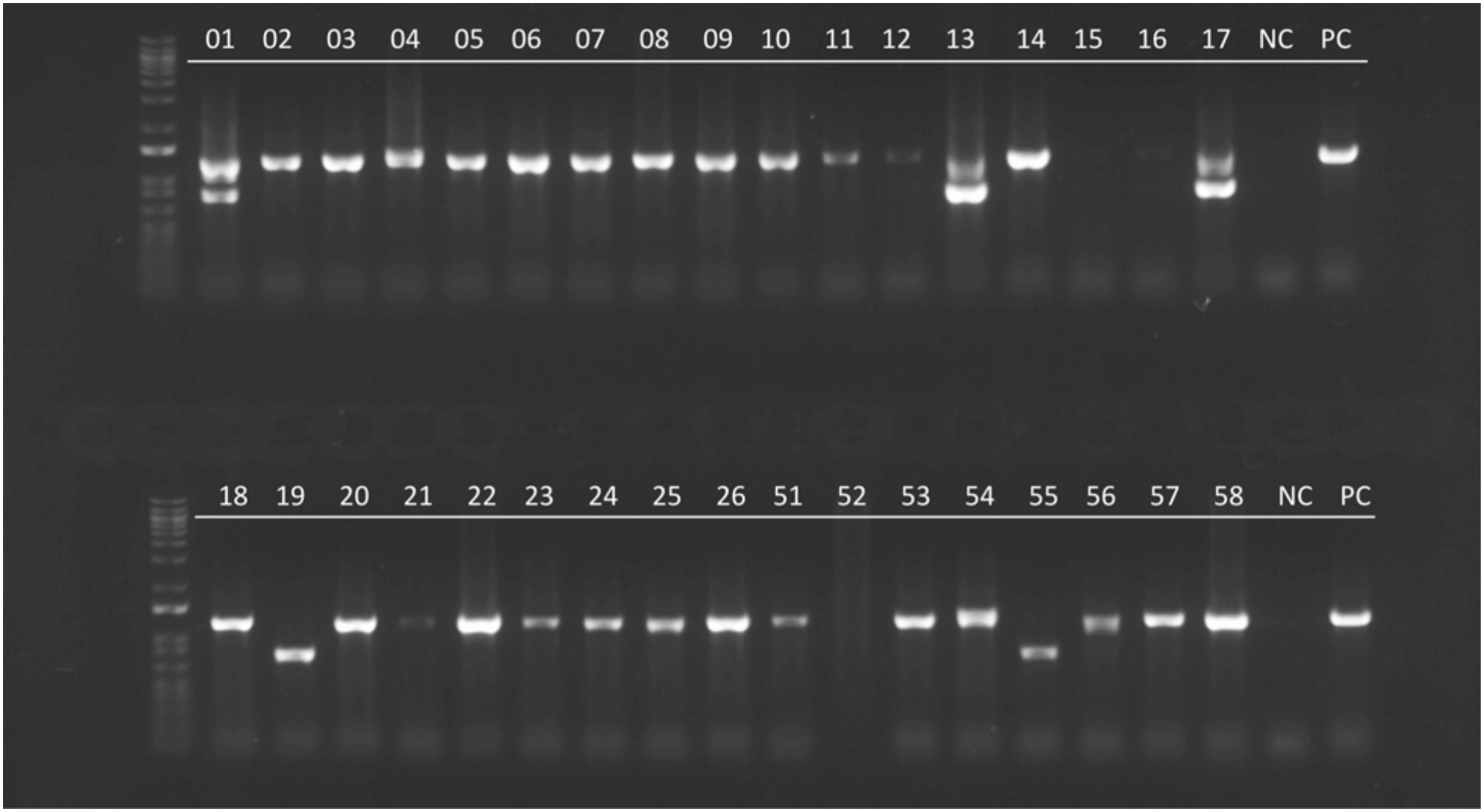
PCR-based detection of targeted segmental deletions at the VYL locus in T-regenerants. Representative agarose gel electrophoresis of PCR amplicons spanning the dual-gRNA target region at the *VYL* locus across independent T-regenerants transformed with the dual-guide RNA vector pGC152. Simultaneous cleavage by g1_VYL and g4_VYL followed by non-homologous end joining results in approximately 767 bp segmental excision, generating truncated lower-molecular-weight PCR products alongside or in place of the wild-type/full-length band. PCR screening of a cohort of 140 green regenerants confirmed segmental deletions in 16.4% (23/140) of individuals evaluated. NC, negative PCR control (no template); PC, positive control (non-edited wild-type template).

**Figure S6.**
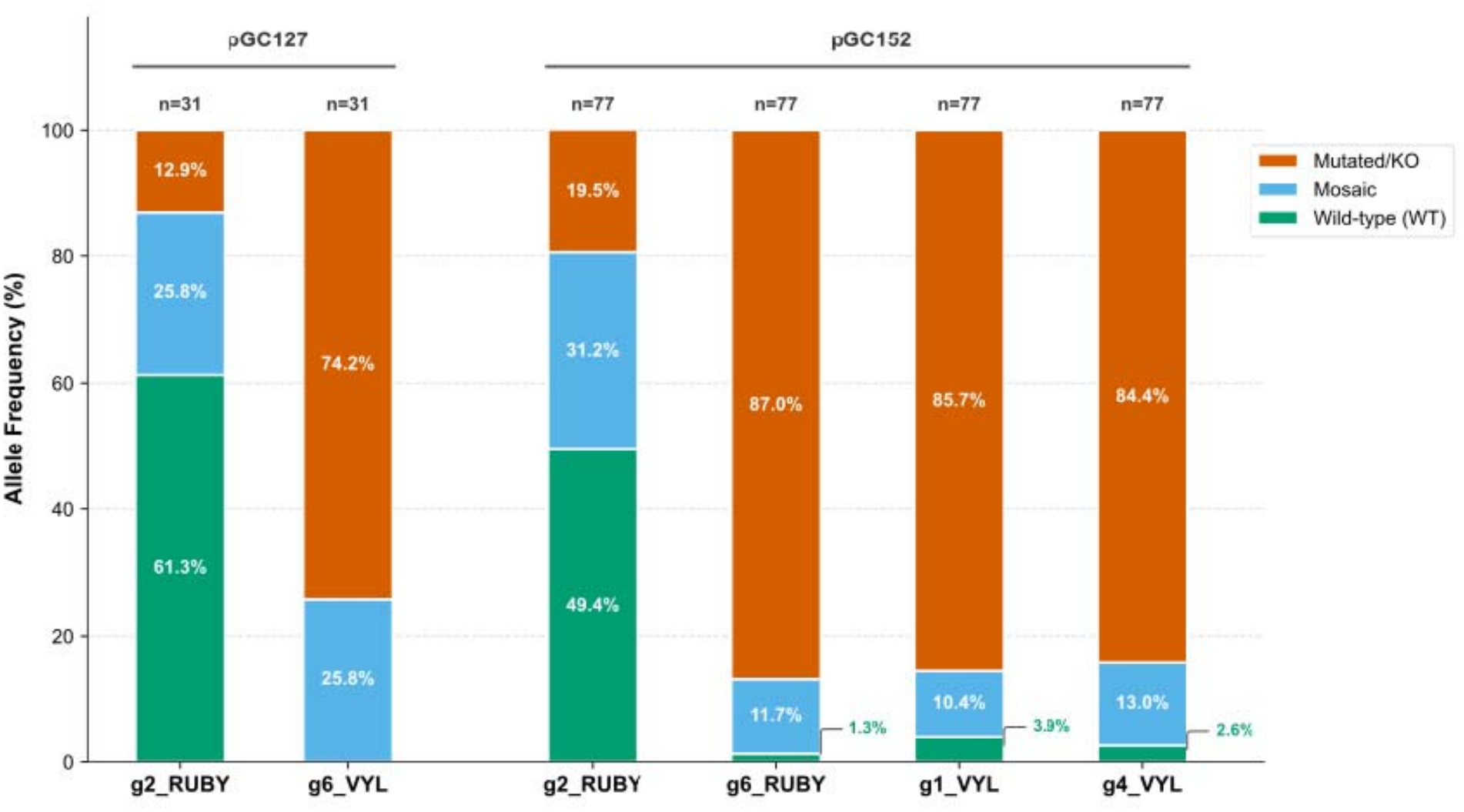
Mutation frequency and allelic distribution of indels induced by individual gRNAs in T-maize regenerants. Stacked bar plots showing the percentage of wild-type (WT, green), mosaic (blue), and mutated/knockout (orange) events for each gRNA in dual (pGC127, *n* = 31) and optimized four-guide RNA (pGC152, *n* = 77) vectors. In pGC127, low cleavage efficiency of g2_RUBY (19/31 WT) resulted in frequent visual escapes despite high target activity at g6_VYL. In pGC152, incorporation of highly active g6_RUBY (67/77 mutated) drove extensive reporter disruption, matching the high editing efficiencies of g1_VYL and g4_VYL.

**Figure S7.**
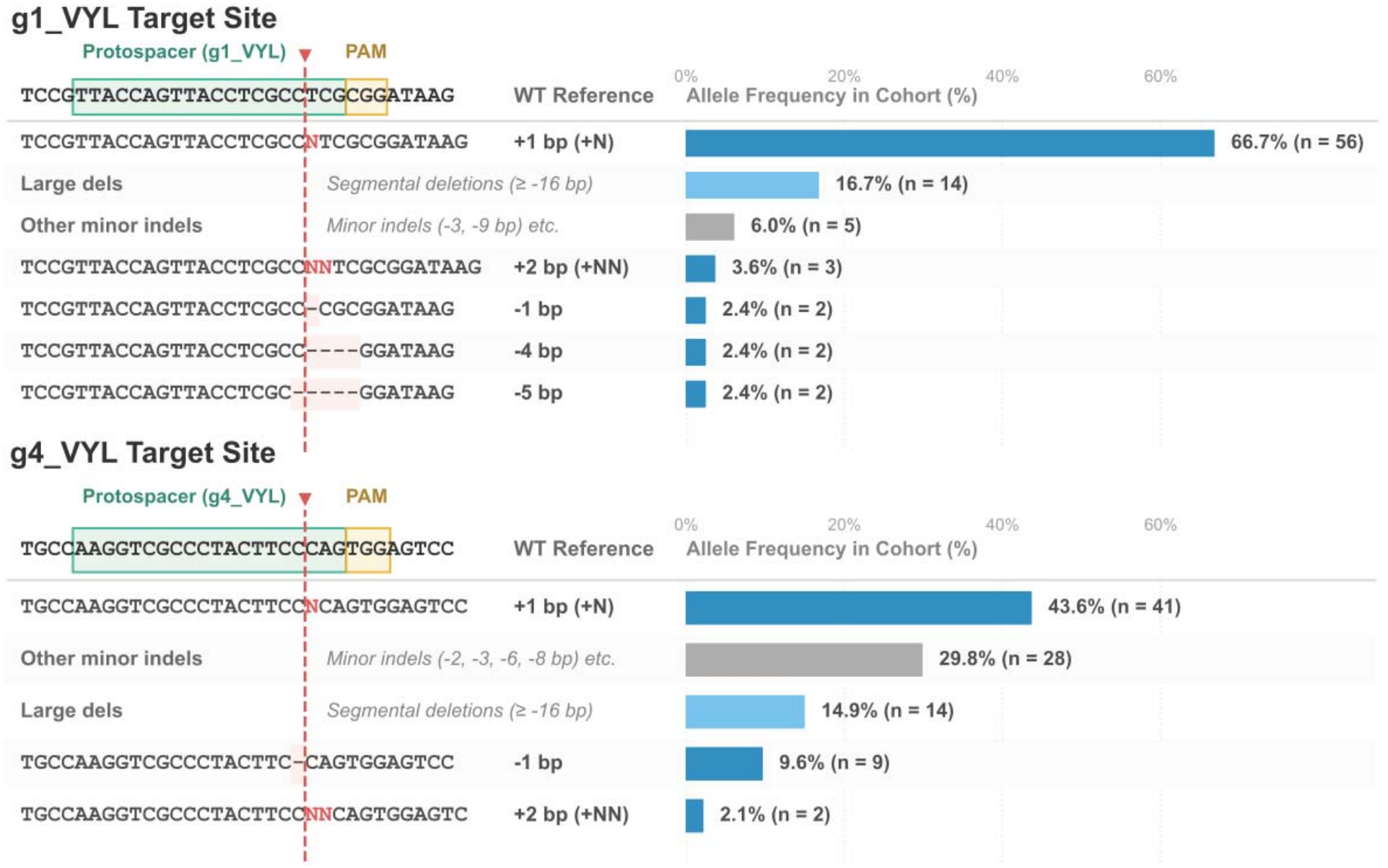
Representative VYL alleles induced by g1_VYL and g4_VYL (pGC152). Protospacers are highlighted in green, PAM sequences in yellow, deletions are indicated by hyphens, and insertions in red. Indel sizes and allele frequencies are shown on the right. CRISPR/Cas9 editing analysis revealed distinct mutation profiles at both VYL target sites. At g1_VYL, the most frequent outcome was a +1 bp insertion (66.7%), followed by large deletions (16.7%). At g4_VYL, +1 bp insertions were also predominant (43.6%), accompanied by minor indels (29.8%) and large deletions (14.9%). Overall, both targets showed evidence of efficient editing, with diverse insertion and deletion events, highlighting variation in editing outcomes between target sites.

## Supplementary Tables

**Table S1.**
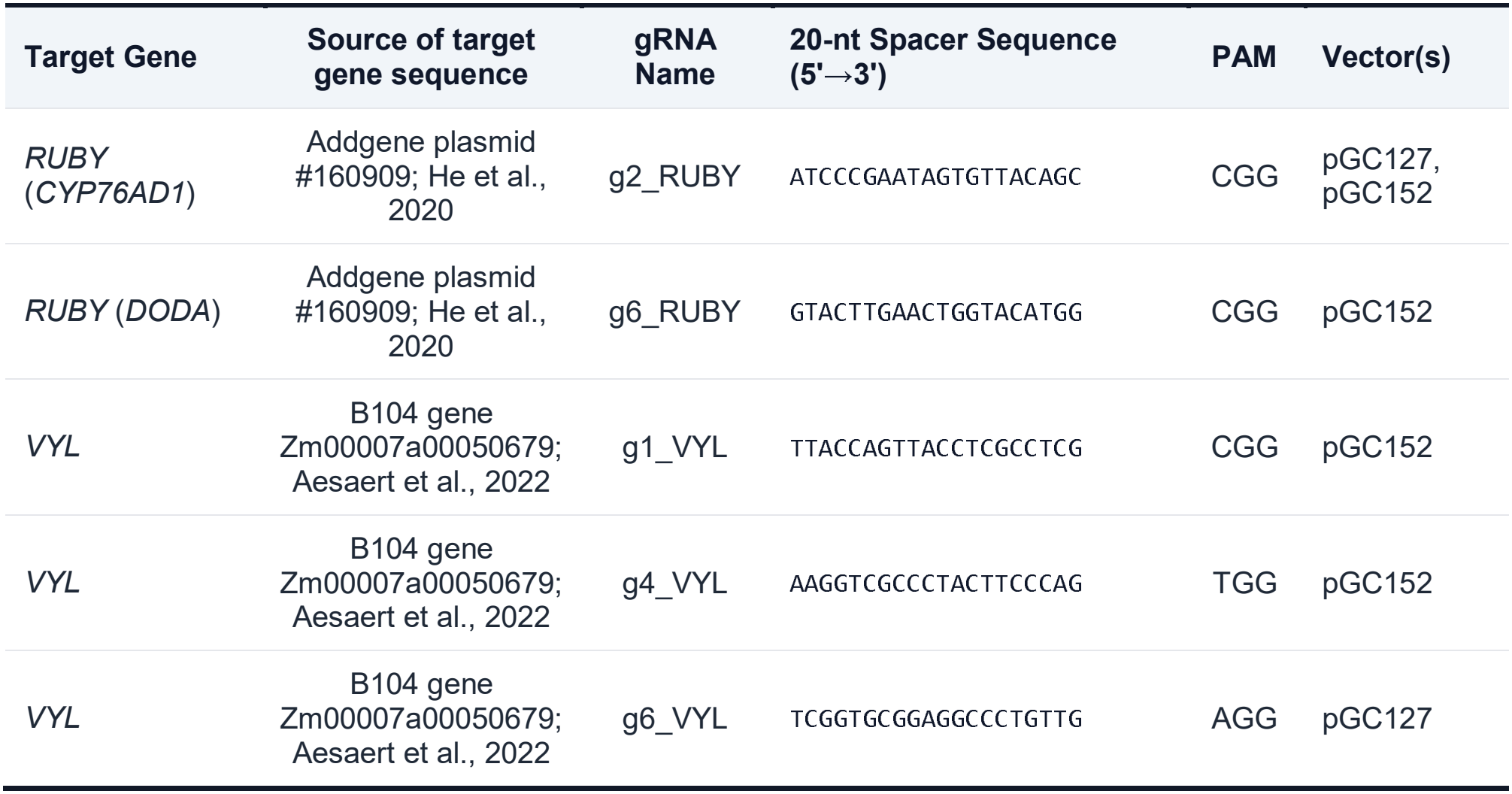
Target sequences of gRNAs used in this study.

**Table S2.**
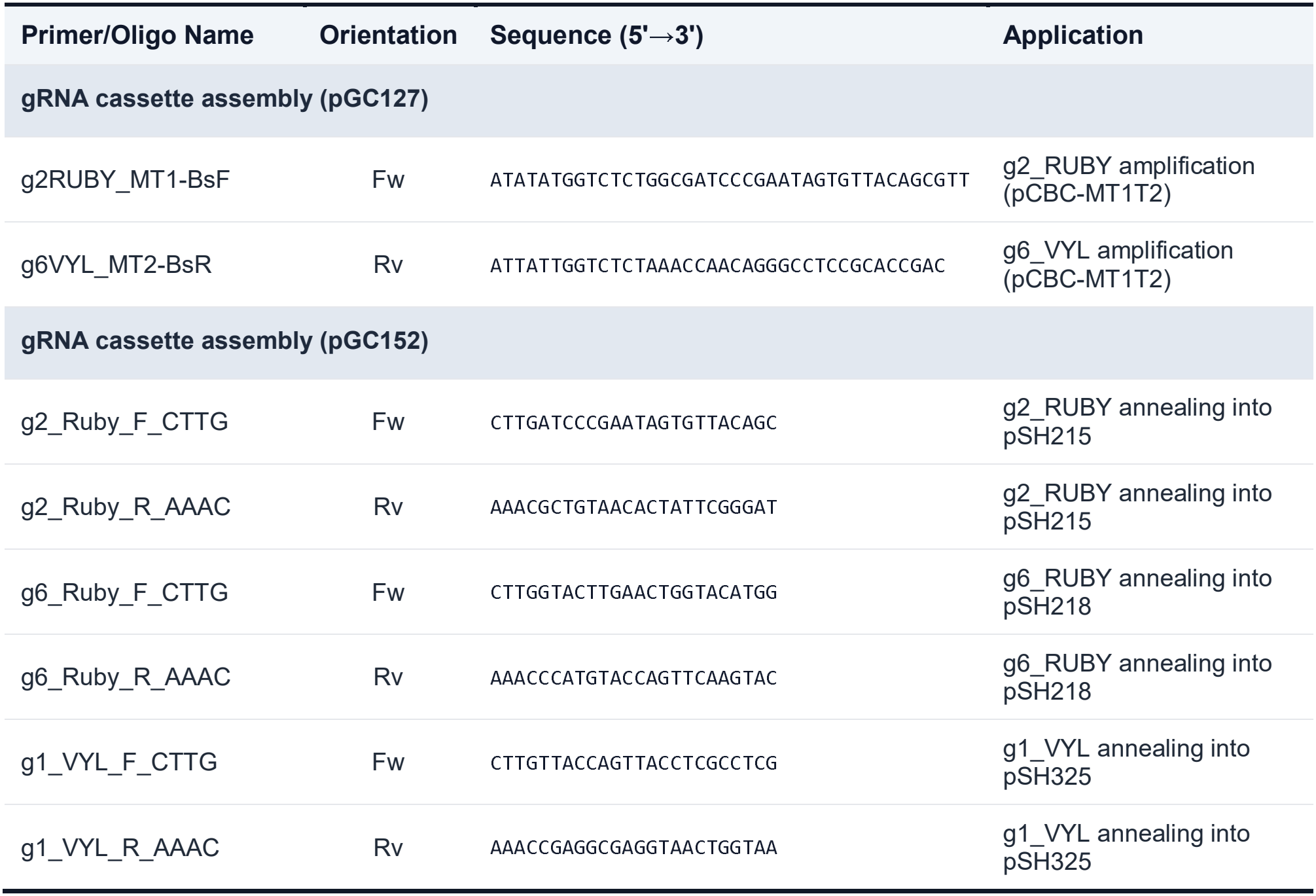
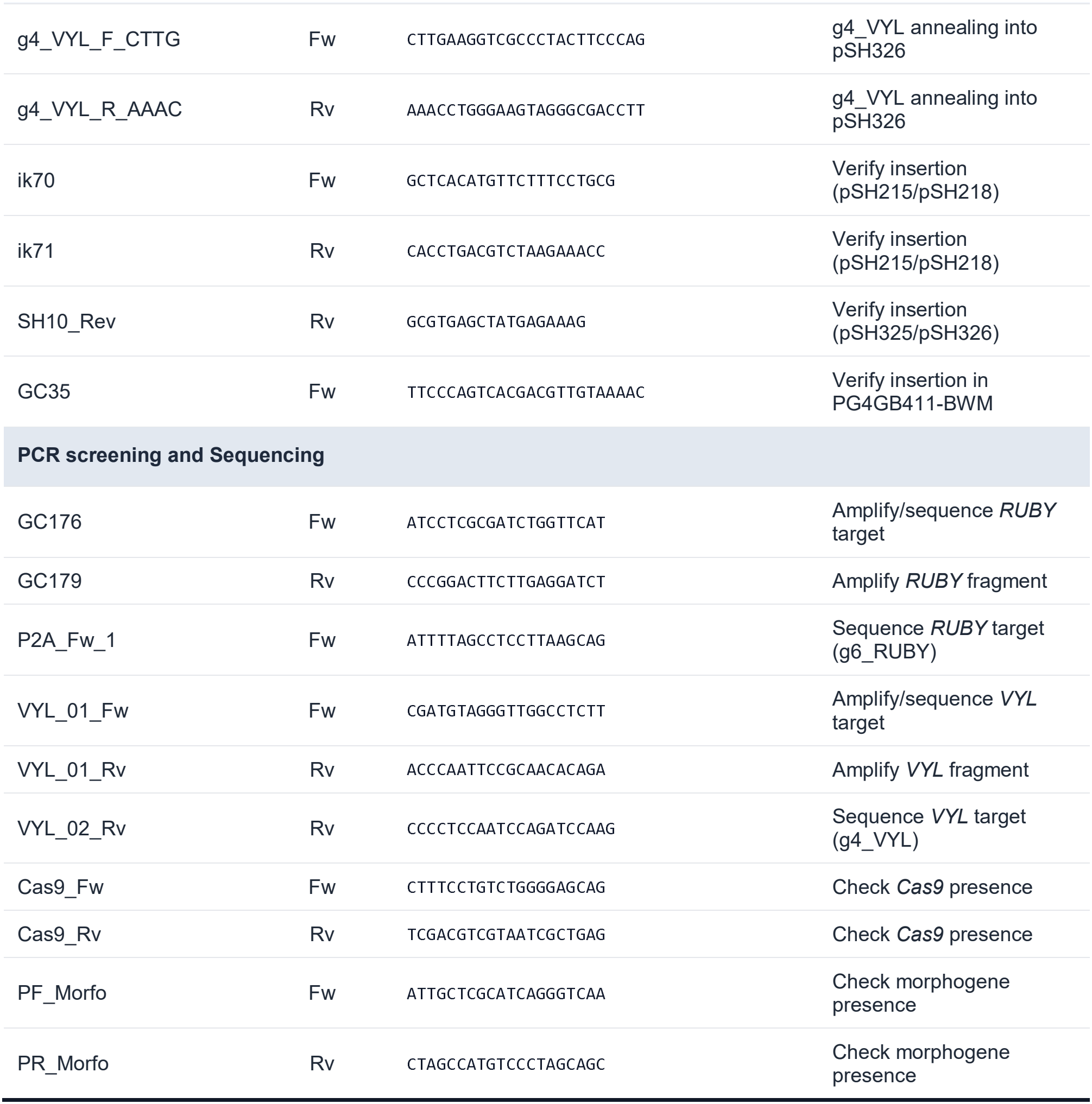
Oligonucleotides and primers used for vector construction and PCR screening.

**Table S3.** Cross-tabulation of RUBY visual phenotypes and *VYL* target genotypes in T-regenerated plants. The table compares the fidelity of the visual proxy between the dual-guide RNA vector (pGC127) and the optimized four-guide RNA vector (pGC152). *RUBY* molecular status was determined by genotyping as Knockout (complete *RUBY* disruption), Mosaic (partial *RUBY* disruption), or Wild-Type (intact *RUBY*). Target *VYL* genotypes were determined by Sanger sequencing.

| **Vector** | ***RUBY* Molecular Genotype** | ***VYL* Knockout (Homozygous/Biallelic)** | ***VYL* Mosaic / Heterozygous** | ***VYL* Wild-Type** | **Total Genotyped** |
|---|---|---|---|---|---|
| **pGC127**<br>*(n = 60)* | Knockout (*RUBY* KO) | 5 | 0 | 0 | **5** |
|  | Mosaic (*RUBY* partial) | 2 | 5 | 0 | **7** |
|  | Wild-Type (*RUBY* WT) | 16 | 3 | 29 | **48** |
|  | **Total** | **23** | **8** | **29** | **60** |
| **pGC152**<br>*(n = 84)* | Knockout (*RUBY* KO) | 64 | 2 | 2 | **68** |
|  | Mosaic (*RUBY* partial) | 8 | 0 | 0 | **8** |
|  | Wild-Type (*RUBY* WT) | 1 | 0 | 7 | **8** |
|  | **Total** | **73** | **2** | **9** | **84** |

**Table S4.** Genotypic characterization of T-parents and Mendelian segregation patterns of *cas9, RUBY*, and target mutations in T-progeny. *Cas9*-negative and *RUBY*-negative statuses were determined by PCR in the T-generation. Target *VYL* genotypes were confirmed by Sanger sequencing and Synthego ICE analysis. Segregation of the hemizygous *RUBY* reporter adhered to expected Mendelian ratios in backcrosses (1:1 ratio; pooled χ^2^ test, p > 0.3) and selfed progeny (3:1 ratio; χ^2^ test, p = 0.102). Deviations from expected *cas9* Mendelian ratios in Exp-06-21 and Exp-06-38 (high proportion of *cas9*-negative T-) likely reflect chimeric T-regenerants where *cas9* integration was restricted to somatic tissues. Crucially, the absence of the *cas9* transgene in T-parents Exp-05-17 and Exp-05-61, coupled with the recovery of edited T-progeny, confirms transient *cas9* expression and activity without stable T-DNA integration, yielding transgene-free mutant progeny.

| **T□ Event ID** | **T□ Phenotype** | **T□ *cas9* Status** | **Cross Type** | **Total T□ Screened (N)** | ***cas9*-negative T□ (%)** | ***RUBY*-negative T□ (%)** | **Double-Negative T□ (*cas9□*/*RUBY□*) (%)** | **Detected *VYL* Genotypes in Double-Negative T□ Progeny** |
|---|---|---|---|---|---|---|---|---|
| **Exp-05-17** | Green | Negative | Backcross | 25 | 25 (100%) | 12 (48.0%) | 12 (48.0%) | Heterozygous (+1/WT) |
| **Exp-05-61** | Green | Negative | Backcross | 27 | 27 (100%) | 16 (59.3%) | 16 (59.3%) | Heterozygous (−5/WT), WT |
| **Exp-06-18** | Sectorial | Positive | Self | 32 | 22 (68.8%) | 12 (37.5%) | 5 (15.6%) | Homozygous (−5/−5, −4/−4), WT |
| **Exp-06-21** | Sectorial | Positive | Backcross | 31 | 30 (96.8%) | 10 (32.3%) | 10 (32.3%) | Heterozygous (−1/WT, +1/WT), WT |
| **Exp-06-38** | Green | Positive | Backcross | 29 | 29 (100%) | 16 (55.2%) | 16 (55.2%) | Wild-type (WT/WT; T<sub>0</sub> false positive) |
| **Overall** | — | — | — | **144** | **133 (92.4%)** | **66 (45.8%)** | **59 (41.0%)** | *13 confirmed* VYL *edited mutants* |

